# Keeping an eye on the weakly electric mormyrid fishes: Diversification of LWS opsins and retinal organization

**DOI:** 10.64898/2026.12.11.766156

**Authors:** Gina Maria Sommer, Adrian Indermaur, Arnold Roger Bitja Nyom, Pradeep Kumkar, Xavier Deupi, Flurin S. Hidber, Seth A. Frazer, Todd H. Oakley, Fanny de Busserolles, Zuzana Musilova

## Abstract

Vision in mormyrid fishes has traditionally been viewed as secondary to their specialized electric sense. Here, we investigate molecular and anatomical adaptations of their visual system, focusing on opsin evolution and retinal organization in nine species from Cameroon. Despite remarkable species diversity, mormyrids show a conserved opsin gene expression profile dominated by two *lws* ancient teleost paralogs. These different LWS opsins compensate for the ancestral loss of RH2, with LWS1 (red-sensitive) prevailing and complemented by LWS2 (green-sensitive) and SWS2. We have used machine-learning tools and molecular modelling to identify key amino acid substitutions differentiating the paralogs: T269A, Y261A and notably M208L, a previously unrecognized site of functional effect in vertebrate (rhod)opsins. Anatomically, mormyrids exhibit unique photoreceptor bundles and divergent retinal ganglion cell topographies in the retina. Most species show an area centralis, extending into a weak horizontal streak, whereas *Mormyrops* and *Mormyrus* have independently evolved a peak density of cells in the ventral area, potentially linked to trophic specializations. Interestingly, the density of ganglion-cells and photoreceptor bundles do not correlate. Our results demonstrate that vision, far from secondary, has undergone dynamic molecular and anatomical adaptation in mormyrids.

## Introduction

The Mormyridae (elephant fishes) are a diverse family of freshwater fishes restricted to African water bodies. They typically inhabit turbid, low-light environments in which dissolved organic matter preferentially absorbs short wavelengths, resulting in red-shifted light conditions. Mormyrid diversification and sympatric coexistence have been argued and demonstrated to be driven by electroreception, a sensory modality that has been studied extensively relative to other senses. In contrast, comparative data on mormyrid ecology and life history remain scarce, and, given their reported nocturnal activity (Moller et al., 1979) and their exceptional reliance on electroreception for navigation (Lissmann and Machin, 1958; Bastian, 1986; von der Emde, 1998b, 1999), vision has long been assumed to play a subordinate role. However, this assumption was challenged early on: Moller et al. (1982) demonstrated visual involvement in social interactions in *Gnathonemus petersii*, and von der Emde and Bleckmann (1998) showed that vision also contributes to foraging behavior.

Vision is a key sensory modality that enables animals to navigate and interact with their environment, and eye structure is often closely matched to ecological demands. The diversity of eye designs, from simple light-sensitive cups to complex camera-type eyes, reflects this adaptive tuning and is a central focus of visual ecology (Land & Nilsson, 2012). In vertebrates, vision relies on an inverted retina that develops from the forebrain, in which light is detected by rod and cone photoreceptors before signals are transmitted to the brain. These photoreceptors contain visual pigments composed of a light-absorbing chromophore bound to an opsin protein that largely determines their spectral sensitivity (Land & Nilsson, 2012; Lamb, 2013). The presence of multiple opsins with distinct spectral sensitivities enables color vision by allowing discrimination among different wavelengths of light (Cortesi et al., 2015).

Vertebrate vision relies on five major opsin classes: LWS (long-wavelength-sensitive), RH2 (medium-wavelength-sensitive), SWS1 and SWS2 (short-wavelength-sensitive), all expressed in cones, and RH1 (rhodopsin), expressed in rods (Bowmaker et al., 2008). Opsin gene evolution is tightly linked to adaptation to photic environments and has been implicated in ecological divergence and speciation. Aquatic light environments are particularly heterogeneous, and spectral tuning can be achieved at the molecular level through substitutions at a small number of key amino acid sites near the chromophore-binding pocket (Yokoyama et al., 2008; Zhou et al., 2014). In vertebrate rhodopsins, several such sites are well characterized and often involve polarity-changing substitutions, including the canonical tuning sites 261 and 269 (bovine rhodopsin numbering; e.g., Yokoyama 2008).

Red–green spectral tuning has been studied in particular detail, leading to the formulation of the “five-sites rule” (Yokoyama and Radlwimmer, 1998) and the OH-rule (Sekharan et al., 2012). Convergent amino acid replacements underlying LWS tuning have been documented between teleost fishes and primates (Cortesi et al., 2026). Beyond sequence evolution, visual sensitivity is further shaped by differential opsin gene expression, which modulates photoreceptor composition and spectral sensitivity across both evolutionary (Carleton & Kocher, 2001) and developmental timescales (Lupše et al., 2022).

Teleost fishes exhibit extensive opsin gene turnover, with repeated losses and duplications associated with their third round of whole-genome duplication (3R; Ravi & Venkatesh, 2018), which generated paralogs of both RH1 (Chen et al., 2018) and LWS (Liu et al., 2019) opsins. The two LWS paralogs found in mormyrids (LWS1 and LWS2) derive from this ancient duplication and, outside osteoglossiforms, have been retained only in characins (Ostariophysi; Escobar Camacho et al., 2020) and tarpons (Elopomorpha; Cortesi et al., 2026). Subsequent neofunctionalization has resulted in a median of approximately seven visual opsin genes in teleost genomes (Musilová et al., 2019).

Mormyrids possess a so-called *grouped retina*, a distinctive retinal organization in which photoreceptors are arranged into spatially separated bundles (Franz, 1921; McEwan, 1938; Ciali et al., 1997; Francke et al., 2014). This structure was first described in mormyrids by McEwan (1938), who showed that the bundles are organized in a regular hexagonal pattern. In the light-adapted state, cone outer segments occupy the base of the photoreceptor cup, while rod outer segments are positioned behind each cup. Under dark-adapted conditions, rod outer segments migrate apically to the same level as the cone outer segments, allowing rods and cones to be active simultaneously and enabling vision at deep red wavelengths (Kreysing et al., 2012).

While photoreceptors determine spectral sensitivity and tuning, retinal ganglion cells constitute the final output layer of the retina and therefore their density set the upper limit of spatial visual resolution (Collin & Pettigrew, 1989). Ganglion cell density can be quantified through retinal topography using whole-mounted retinas (Stone, 1981; Ullmann et al., 2012), a method that enables examination of the entire retinal surface and the detection of regions with elevated cell densities or specialized retinal features. These retinal specializations, which enhance visual acuity within specific portions of the visual field, are generally categorized as either areas - characterized by a centralised increase in cell density, or streaks, where increased density extends along a retinal axis. Variation in the type and position of these specializations is often linked to species-specific ecological and behavioural demands and, in fishes, has been associated with habitat use, feeding strategies, predator or conspecific detection, and ontogenetic stage (Collin & Pettigrew, 1988a,b; de Busserolles et al., 2014, 2021; Luehrmann et al., 2020; Shand et al., 2000; Stieb et al., 2019; Tettamanti et al., 2019).

In this study, we aimed to investigate the role of vision in mormyrids by integrating molecular analyses of opsin gene evolution (genomics and transcriptomics) with anatomical assessments of retinal specializations. To capture the evolutionary dynamics of the group, we adopted a comparative approach across multiple mormyrid species and relevant outgroups. At the molecular level, our objectives were to characterize the visual opsin gene repertoire and patterns of opsin gene expression across all species. We focused particularly on the two LWS opsins responsible for long-wavelength sensitivities (red to green) and employed machine-learning tools to identify key amino acid sites, complemented by structural modeling to examine the effects of specific residues on opsin function. At the anatomical level, we analyzed retinal morphology, specifically the densities of photoreceptors and ganglion cells. Together, these analyses allowed us to infer the evolution of vision in mormyrids, identify instances of parallel evolution of similar retinal modifications in distinct lineages, and detect potential microhabitat-driven adaptations in closely related species coexisting in the same river sections.

## Results

### Molecular evolution of the opsin genes

To characterize the opsin gene repertoire, we analyzed 33 transcriptomes from nine mormyrid species spanning the phylogeny and complemented these data with whole-genome sequences for each species and one outgroup transcriptome (Table S1). We identified four visual opsins in mormyrids: rod RH1 and cone SWS2, LWS1, and LWS2. Notably, RH2 and SWS1 found in other fish groups were absent from both transcriptomes and genomes (Table S1). Comparison of opsin sequences across species revealed substantial sequence diversity for all four opsins (Figure 1B), with LWS2 exhibiting the greatest variability, showing up to 38 amino acid substitutions among species (Figure 1C).

**Figure 1.**
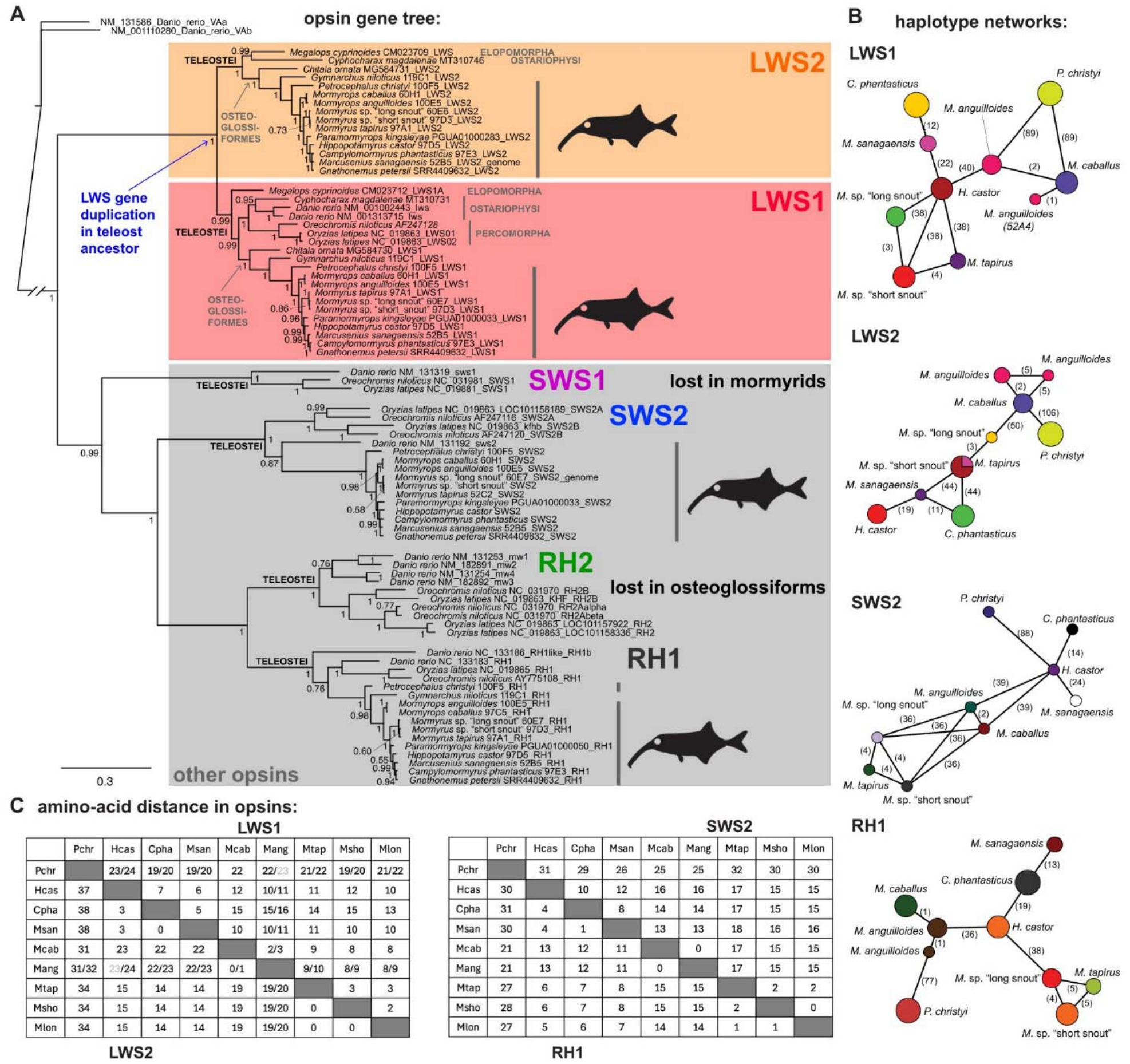
**Evolution and diversity of the opsin genes**. A) Gene tree including all known classes of vertebrate visual opsins, i.e. one rod (RH1) and four cone (SWS1, SWS2, RH2 and LWS) opsins. Selected model species (medaka, tilapia, zebrafish), as well as other osteoglossiform species included together with mormyrids. The sister position of the lws1 and lws2 paralogs show the duplication even at the teleost ancestor. (B) Haplotype networks based on nucleotide sequences of the four opsins genes (one rod rhodopsin rh1 and three cone opsins lws1, lws2 and sws2). (C) Amino-acid distances (number of variable amino acids) among species for each opsin gene.

We further studied the evolution of the two *lws* gene copies. LWS1, the red-sensitive opsin, is found across most teleosts, whereas LWS2, which is green-shifted, has been retained only in osteoglossiforms, some elopomorphs (tarpons), and in characins (Ostariophysi). By performing phylogenetic analysis, we confirm the identity of the two *lws* paralogs (*lws1*, *lws2*) as result of ancient gene duplication which happened in the teleost ancestor (Figure 1A).

Opsin gene expression profiles look similar for most species. Unsurprisingly, the *rh1* rhodopsin gene (rhodopsin-1 rod opsin) was the predominantly expressed opsin gene in all mormyrids, ranging from 91.9% of total opsins in *Campylomormyrus phantasticus* to 98.8% in *Marcusenius sanagaensis*. Of the three cone opsin genes, the longer-shifted copy of *lws1* is found as the predominantly expressed one in all mormyrids (over 90% of the cone opsins in most individuals; Table 1; Figure 2). The green-shifted paralog, *lws2*, and the blue-sensitive *sws2* opsin gene are expressed in much lower levels, and in some species even marginally (< 1%; Figure 2; Table 1).

**Figure 2.**
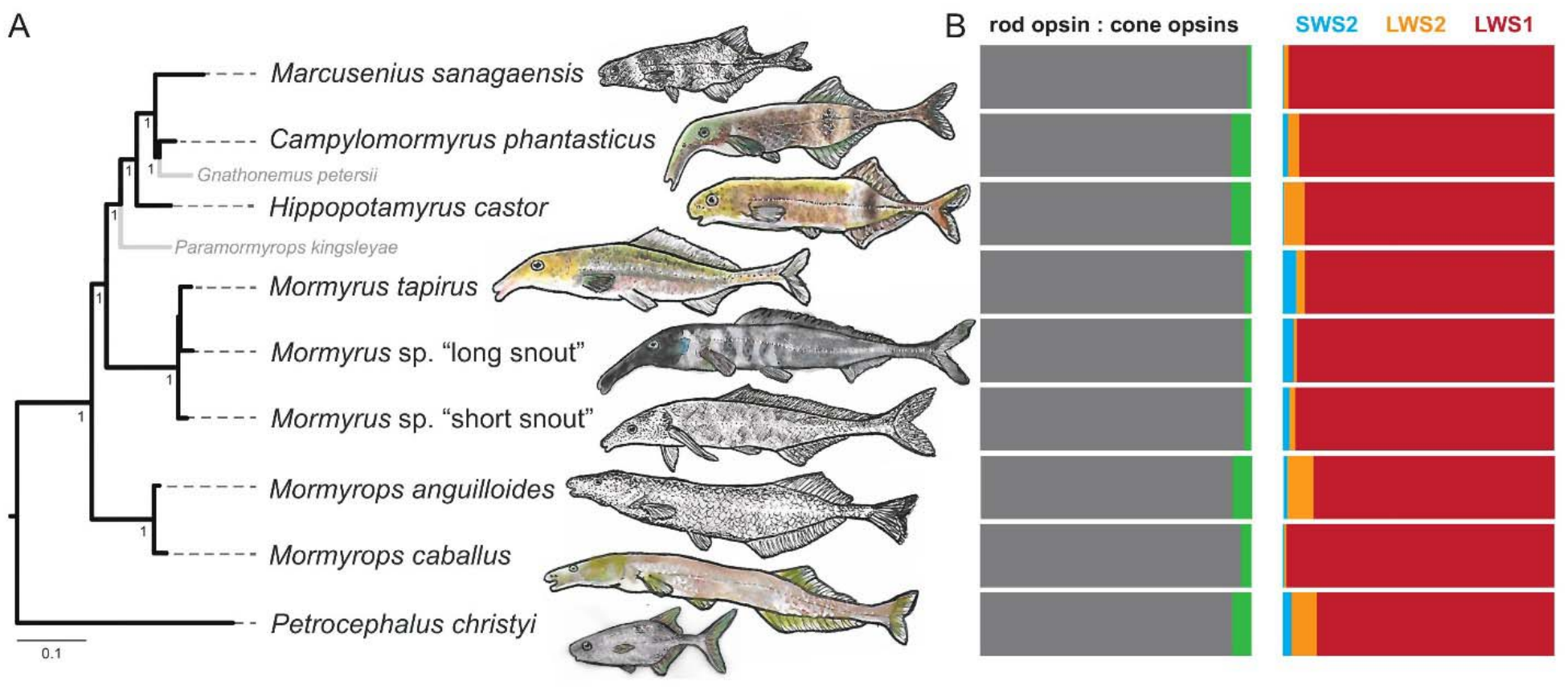
**Molecular basis of the visual system in nine mormyrid species**. (A) Species tree of the studied mormyrid species based on the 237 BUSCO genes retrieved from the retina transcriptome. The phylogenetic position of other two known model mormyrid species, P. kingsleyae and G. petersii, are marked in the tree. Campylomormyrus phantasticus and G. petersii are closely related, and their opsin sequences are virtually identical. (B) Mean proportional opsin gene expression in the nine mormyrid species in percentages based on FPKM values. Left: rod to cone opsin proportions, Right - proportions of the cone opsin genes (sws2 - blue-sensitive, lws2 - green shifted paralog, lws1 - red-sensitive paralog). Each species bar is based on the mean values of 2 to 5 individuals. Individual values of expression are found in Supplementary Table S3.

**Table 1.**
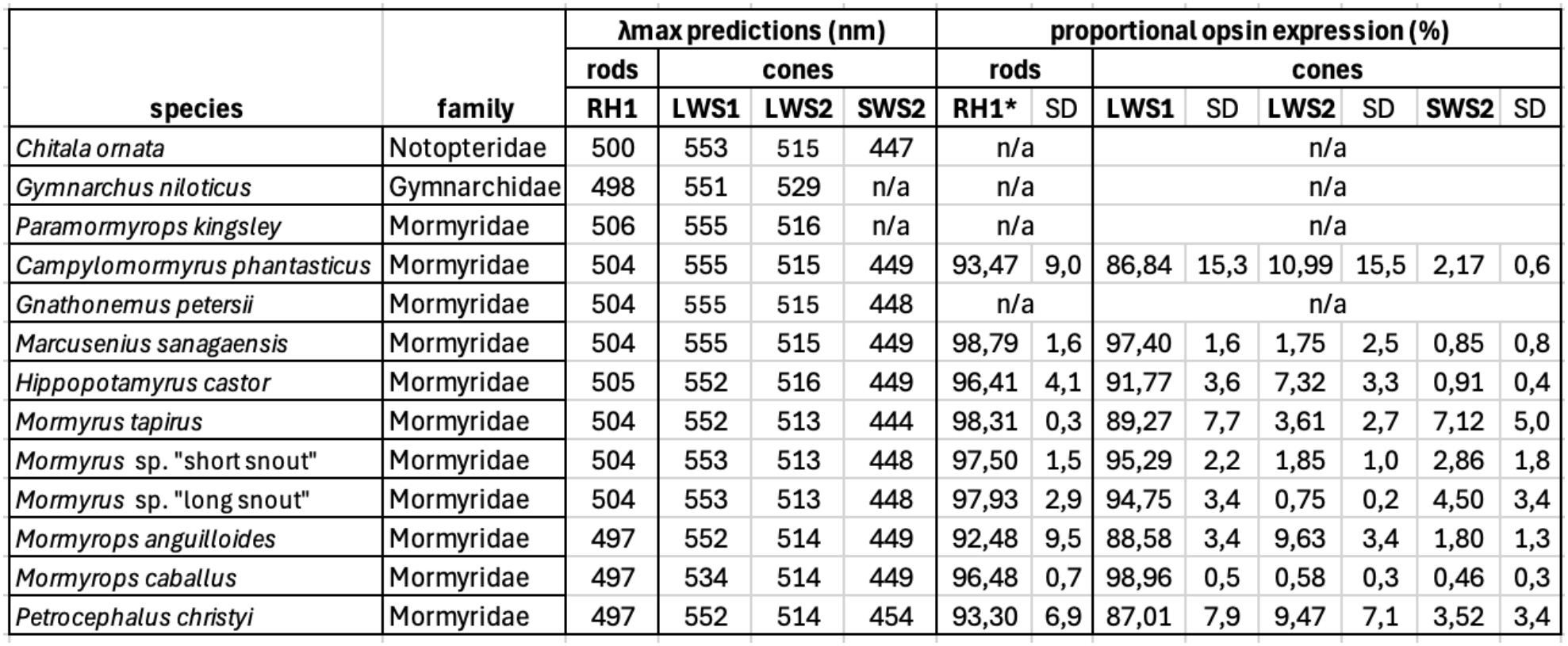
- Predicted spectral sensitivities (λ**max) and proportional opsin gene expression.** Predictions of λmax calculated using OPTICS (Frazer & Oakley, 2026) with the whole-dataset model augmented by Mine-n-Match (MNM) data and amino acid physicochemical property encoding (AA_prop). Predictions using alternative parameter settings are shown in Supplementary Table S4. Proportional expression: RH1 indicates the proportion of rods (from total sum of rods + cones); LWS1, LWS2 and SWS2 indicate the proportion of total cone opsin expression. Two outgroups, C. ornata and G. niloticus, as well as two model mormyrid species, P. kingsleyae and G. petersii added for the λmax predictions only.

| **species** | **family** | **λmax predictions (nm)** |  |  |  | **proportional opsin expression (%)** |  |  |  |  |  |  |  |
|  |  | **rods** | **cones** |  |  | **rods** |  | **cones** |  |  |  |  |  |
|  |  | **RH1** | **LWS1** | **LWS2** | **SWS2** | **RH1\*** | SD | **LWS1** | SD | **LWS2** | SD | **SWS2** | SD |
|---|---|---|---|---|---|---|---|---|---|---|---|---|---|
| *Chitala ornata* | Notopteridae | 500 | 553 | 515 | 447 | n/a |  | n/a |  |  |  |  |  |
| *Gymnarchus niloticus* | Gymnarchidae | 498 | 551 | 529 | n/a | n/a |  | n/a |  |  |  |  |  |
| *Paramormyrops kingsley* | Mormyridae | 506 | 555 | 516 | n/a | n/a |  | n/a |  |  |  |  |  |
| *Campylomormyrus phantasticus* | Mormyridae | 504 | 555 | 515 | 449 | 93,47 | 9,0 | 86,84 | 15,3 | 10,99 | 15,5 | 2,17 | 0,6 |
| *Gnathonemus petersii* | Mormyridae | 504 | 555 | 515 | 448 | n/a |  | n/a |  |  |  |  |  |
| *Marcusenius sanagaensis* | Mormyridae | 504 | 555 | 515 | 449 | 98,79 | 1,6 | 97,40 | 1,6 | 1,75 | 2,5 | 0,85 | 0,8 |
| *Hippopotamyrus castor* | Mormyridae | 505 | 552 | 516 | 449 | 96,41 | 4,1 | 91,77 | 3,6 | 7,32 | 3,3 | 0,91 | 0,4 |
| *Mormyrus tapirus* | Mormyridae | 504 | 552 | 513 | 444 | 98,31 | 0,3 | 89,27 | 7,7 | 3,61 | 2,7 | 7,12 | 5,0 |
| *Mormyrus* sp. "short snout" | Mormyridae | 504 | 553 | 513 | 448 | 97,50 | 1,5 | 95,29 | 2,2 | 1,85 | 1,0 | 2,86 | 1,8 |
| *Mormyrus* sp. "long snout" | Mormyridae | 504 | 553 | 513 | 448 | 97,93 | 2,9 | 94,75 | 3,4 | 0,75 | 0,2 | 4,50 | 3,4 |
| *Mormyrops anguilloides* | Mormyridae | 497 | 552 | 514 | 449 | 92,48 | 9,5 | 88,58 | 3,4 | 9,63 | 3,4 | 1,80 | 1,3 |
| *Mormyrops caballus* | Mormyridae | 497 | 534 | 514 | 449 | 96,48 | 0,7 | 98,96 | 0,5 | 0,58 | 0,3 | 0,46 | 0,3 |
| *Petrocephalus christyi* | Mormyridae | 497 | 552 | 514 | 454 | 93,30 | 6,9 | 87,01 | 7,9 | 9,47 | 7,1 | 3,52 | 3,4 |

### Molecular basis of spectral divergence between LWS paralogs

The two *lws* paralogs are evolutionary ancient, and most likely originated during the teleost-specific whole genome duplication. In total, there are approximately 80 variable amino acid sites between the two *lws1* and *lws2* paralogs of all species, of which 14 positions have been previously reported to affect spectral sensitivity in teleost fish or other vertebrate groups (Supplementary Table S2). To determine which of these substitutions underlie the functional divergence between the two paralogs, we combined machine-learning predictions of function with structural modelling.

We first predicted the maximum spectral sensitivity (λmax) of each paralog using OPTICS (Opsin Phenotype Tool for Inference of Color Sensitivity; Frazer and Oakley, 2026), a machine-learning tool trained on the Visual Physiology Opsin Database (VPOD; Frazer et al., 2024) (Table 1; Supplementary Table S4). The predictions suggest a difference in spectral sensitivity of ∼35 nm between the two LWS opsin paralogs (λmax ≃ 550 nm for LWS1 and ≃ 515 nm for the green-shifted LWS2; Table 1, Supplementary Table S4).

To identify which animo acid positions contribute most to this spectral difference, we performed systematic *in silico* single-point mutagenesis of the LWS1 and LWS2 opsins of *Campylomormyrus phantasticus*. For each of the 79 variable sites between these two opsins, we generated two reciprocal mutants: one in which the LWS1 residue was substituted with the corresponding LWS2 residue, and one in which the LWS2 residue was substituted with the corresponding LWS1 residue. This yielded 79 single-point LWS1 mutants and 79 single-point LWS2 mutants (Supplementary Table S5). We then used SHAP analysis (SHapley Additive exPlanations, implemented in OPTICS), a method that quantifies the contribution of each amino acid site to the overall λmax prediction, to rank sites by their functional importance. The three most important positions identified were M208 (max 19 nm shift in LWS1_M208L) and the two known tuning sites T269 (max. 14 nm in LWS1_T269A) and Y261 (max. 8 nm in LWS1_Y261F); (Table 2; Supplementary Table S6, S7). Additional sites with an effect over 5 nm in at least one model are 160, 231 and 258 (Supplementary Table S7).

**Table 2.** - Predicted shifts of λ**max for single-point mutants at all variable positions distinguishing LWS1 and LWS2**. Negative values indicate a shift towards shorter wavelengths, and positive values towards longer wavelengths; all 79 variable sites tested, only effects over 2 nm of shift are shown. Data obtained using OPTICS with the whole-dataset model, Mine-n-Match (MNM) augmentation, and amino acid physicochemical property encoding (AA_prop). Full set of tested sites and their effects are in Supplementary Table S5. Predictions using alternative parameter settings for OPTICS are shown in Supplementary Table S4 and S6. While the two known tuning sites 269 and 261 were identified in all tested models, the effect of the previously unnoticed site 208 was found only in three out of eight parameter settings. Amino acid positions are listed as bovine rhodopsin numbering.

| **LWS1** |  | **LWS2** |  |
|---|---|---|---|
| C_phantasticus_LWS1_wildtype | 555 nm | C_phantasticus_LWS2_wildtype | 515,3 nm |
| C_phantasticus_LWS1_M208L | -19 | C_phantasticus_LWS2_L208M | 17 |
| C_phantasticus_LWS1_T269A | -14 | C_phantasticus_LWS2_A269T | 10 |
| C_phantasticus_LWS1_Y261F | -8 | C_phantasticus_LWS2_F261Y | 7 |
| .. |  | C_phantasticus_LWS2_S275G | 2 |
| C_phantasticus_LWS1_S217A | 4 | .. |  |
|  |  | C_phantasticus_LWS2_A217S | -2 |

To validate these findings and test for potential epistatic interactions, we selected the eight most influential sites (208, 269, 261, 160, 118, 164, 217, and 231) based on the SHAP analysis (Supplementary Table S7). and predicted λmax for all 256 possible amino acid combinations on both LWS1 and LWS2 sequence backgrounds. The predictions show that the variation in λmax, as well as the difference between the wild type LWS1 and LWS2, can be largely explained by this set of eight sites (Figure 3). Notably, sites 118 and 217 have an opposite effect to all other sites. We also evaluated whether the combined effect of two sites exceeded their simple addition, which would indicate epistasis. No strong epistatic interactions were revealed, with the combination of 208M and 269T showing the largest deviation (∼ 4nm greater than their simple addition; Supplementary Table S8).

**Figure 3.**
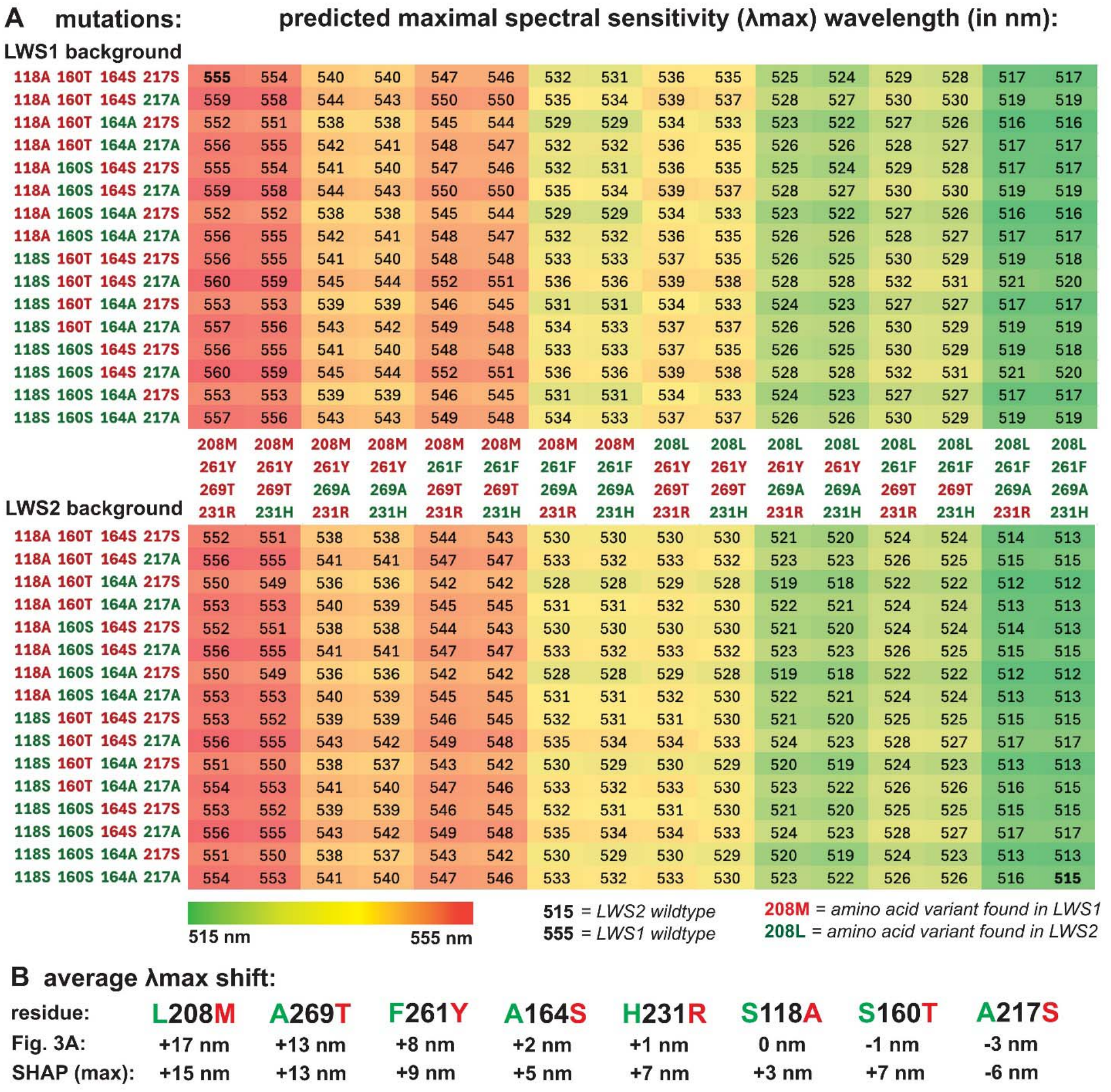
**Predicted λmax values of mormyrid LWS opsin variants**. A) Predictions (in nanometers) for 256 variants of LWS1 (top) and 256 variants of LWS2 (bottom) of Campylomormyrus phantasticus with all LWS1/LWS2 residue combinations in eight key sites (118, 160, 164, 208, 217, 231, 261, 269; bovine rhodopsin numbering). OPTICS parameters: whole-dataset model with Mine-n-Match (MNM) augmentation and amino acid physicochemical property encoding (AA_prop). For LWS1 (top), the wildtype sequence corresponds to the top left cell, and for LWS2 (bottom) to the bottom right cell. Both LWS1 and LWS2 genes reveal similar predictions if these eight residues are changed, suggesting that these sites explain most of the spectral variability between the two LWS paralogs. The background colouration of the λmax ranks from 515nm (highlighted in green) to 555 nm (in red). B) The average of the lmax shift at the tested residues in A), and as identified independently by SHAP analysis (Supplementary Table S7).

To gain mechanistic insight into how the key residues affect spectral tuning, we built three-dimensional structural models of LWS1 and LWS2 of *Campylomormyrus phantasticus* (Figure 4). The sequence identity between LWS1 and LWS2 is 77%, but in the extended binding pocket (<6□of retinal) it increases to 84% (38/45 identical residues; Figure 4A). In the vicinity of retinal, there are only seven different residues between these two opsins (Figure 4B and Supplementary Table S9). Four of these (118, 208, 269, 261) were independently identified by the SHAP analysis as having substantial effects on spectral sensitivity, and together they likely account for much of the ∼35nm difference in λmax between LWS1 and LWS2). Interestingly, positions 208 and 269 are located near the β-ionone ring of retinal, a region known to influence spectral tuning (Figure 4C). In LWS1, M208 and the nearby T269 occlude the putative exit channel of retinal; in LWS2, the less bulky L208 and A269 leave more space around the β-ionone ring. This steric difference may contribute to the observed spectral shift, although the precise mechanism - unlike the polarity-based tuning at sites 261 and 269 - remains to be determined.

**Figure 4.**
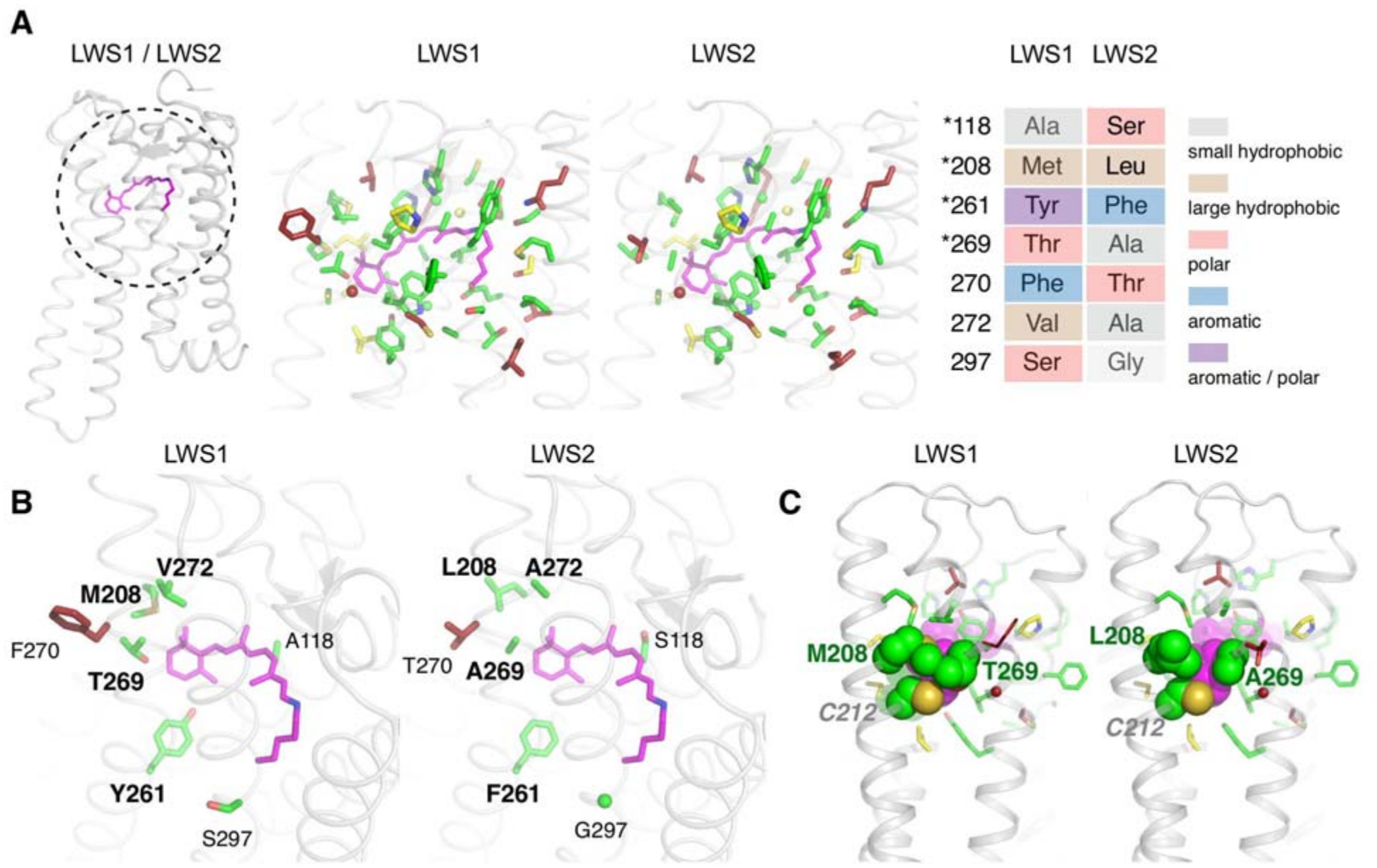
**Structural models of LWS1 and LWS2 opsins of Campylomormyrus phantasticus**. (A) Left: The protein backbone is shown as translucent grey cartoons. Retinal and Lys296 are shown as magenta sticks. The circle depicts the extended binding pocket (6□around retinal). Center: residues in the extended binding pocket shown as sticks colored according to their distance to retinal: close (<4 Å) in green, medium (4-5 Å) in yellow, and far (5-6 Å) in red. Glycines are represented as spheres (Cα). Right: Differences in the binding pockets of LWS1 and LWS2. Residues are colored according to physico-chemical properties. Asterisks (*) indicate residues predicted to influence λmax. (B) Detail of the retinal binding pocket in both LWS opsins. The non-conserved residues are shown as sticks colored according to their distance to retinal. Residues close to the β-ionone ring of retinal are labeled in bold. (C) Different view of the retinal binding pocket in both LWS opsins. The side chains of the key residues 208 and 269, and of C212 for completion, are shown as van der Waals spheres.

### Adaptation of retinal topography and spatial resolving power

We investigated the topographic distribution of ganglion cell in seven mormyrid species and two notopterid outgroups, and of photoreceptorbundles in two focal species.

Ganglion cells topographic distribution revealed a range of retinal specializations, independent of phylogenetic relationships. Three main types of retinal specializations were identified: 1) an area centralis, extending into a weak horizontal streak, observed in *Campylomormyrus phantasticus*, *Mormyrus tapirus*, and possibly *Petrocephalus christyi* (this species is inconsistent across individuals); 2) an area ventralis in two *Mormyrops* species and *Mormyrus* sp. “short snout”; and 3) a large area centralis with a gradual decrease in cell density towards the periphery in both outgroups (*Xenomystus nigri* and *Papyrocranus afer*)(Figure 5). One species, *Hippopotamyrus castor*, possibly showed a fourth pattern with an area centralis in the dorso-nasal part of the retina (Figure 5).

**Figure 5.**
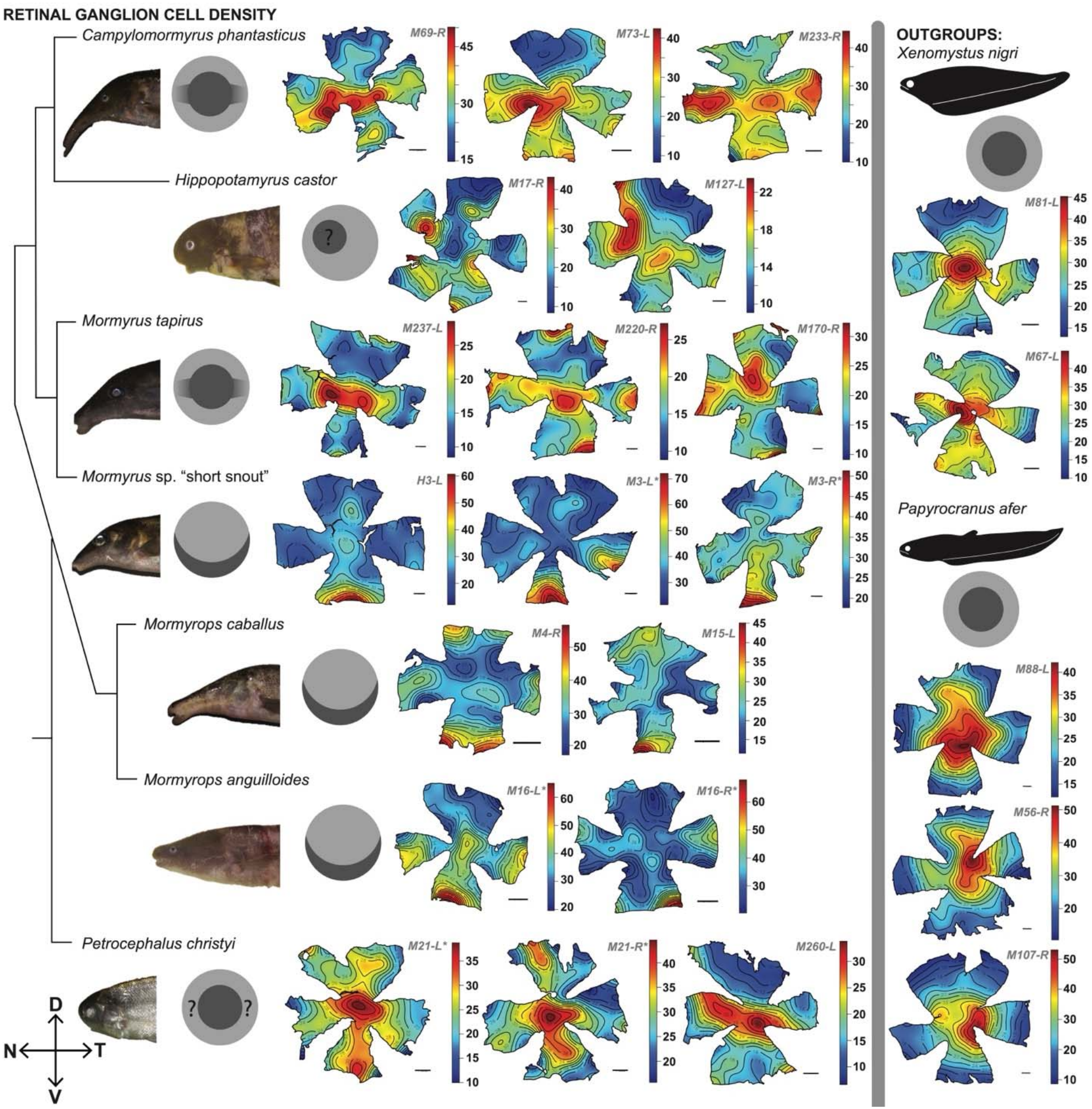
Topographic distributions of the ganglion cells in seven mormyrid species and two notopterid species. Three species have an area centralis with a weak horizontal streak. Three species have an area ventralis. Hippopotamyrus castor present an area in the dorso-nasal part of the retina. The two outgroup species have a large area centralis. For each species we have schematized the eye (grey) and the main retinal specialization (dark grey). On each topographic map, the black lines represent iso-density contours and values are expressed in densities ×10^2^ cells per mm^2^ ; the black arrows indicate the orientation of the retinas. D, dorsal; N, nasal; T, temporal; V, ventral. Scale bars: 1 mm

Based on the peak ganglion cell density, estimated spatial resolving power ranged from 1.73 to 5.31 cpd. Spatial resolving power was generally low in all mormyrids (below 3 cpd; Table 2) with the exception of *Mormyrus* sp. “short snout” which had a higher spatial resolving power (3.49-4.65 cpd), comparable to the notopterid outgroup *Papyrocranus afer* (on average over 4 cpd), whereas the cpd value of the other notopterid outgroup, *Xenomystus nigri,* does more align with the other mormyrid species with a spatial resolving power below 3 cpd (2.33-2.76 cpd; Table 2).

Similarly to previous studies, we found that all Mormyrid species analysed possessed a grouped retina with photoreceptor bundles. Topographic distribution of photoreceptor bundles was investigated in two focal species *Mormyrus tapirus and Mormyrops anguilloides.* In both species, bundle topography revealed higher cell densities at the periphery along the retinal margins, with a rapid decrease in density towards the centre of the retina (Figure 6).

**Figure 6.**
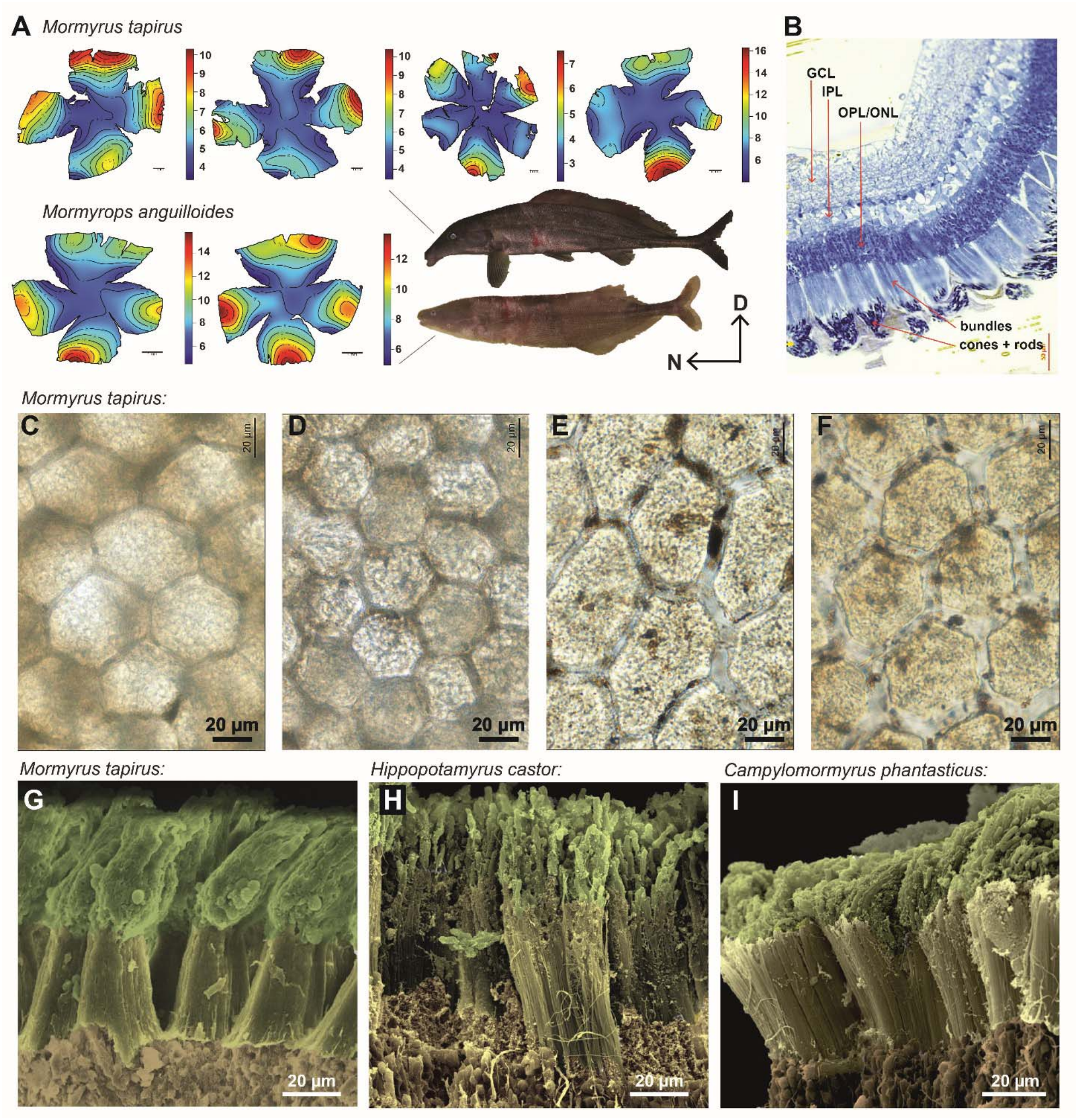
**Photoreceptor bundles in the mormyrid group retina**. (A) Topographic distribution of photoreceptor (rod and cone) bundles in Mormyrus tapirus and Mormyrops anguilloides. Both species showed similar distribution pattern with photoreceptor bundle density highest values at the retina margins meaning the largest bundles are in the center of the retina. On each topographic map, the black lines represent iso-density contours and values are expressed in densities ×10^2^ cells per mm^2^; the black arrow indicates the orientation of the retinas. N, nasal; D, dorsal. Scale bars: 1 mm. (B) Cross-section through retina of Mormyrus tapirus with photoreceptor bundles, outer plexiform layer (OPL), outer nuclear layer (ONL), inner plexiform layer (IPL) and ganglion cell layer (GCL). (C)-(F). Photos of the photoreceptor bundles: (C+D) perfipheral (C, D) and central (E, F) part of the retina in Mormyrus tapirus. Scale bar for (C)-(F) = 20 µm. (G)-(I). Pseudocolored SEM cross-sections show photoreceptor bundles extending above the outer nuclear layer. Comparison of three different species, (G) Mormyrus tapirus, (H) Hippopotamyrus castor, (I) Campylomormyrus phantasticus.

In *Mormyrus tapirus*, photoreceptor bundles exhibited a narrow proximal region extending from the outer nuclear layer (ONL) and an expanded distal region, with individual photoreceptors appearing more tightly packed throughout each bundle than in the other two species. In *Hippopotamyrus castor* and *Campylomormyrus phantasticus*, bundles were approximately columnar, maintaining a relatively uniform diameter along their length without conspicuous distal expansion. In all three species, outer-segment surfaces bore granules consistent with pigment granules, and the distance between the ONL and the outer-segment region was approximately 40 µm in the examined specimens (Fig. 6G–I).

## Discussion

Mormyrids, long considered to possess a limited visual system largely supplanted by electrolocation, appear to have a well-developed and specialized vision after all. Here, we provide evidence at multiple biological levels: at the molecular level, through the retention and differential expression of two lws opsin paralogs; at the protein level, through machine-learning predictions and structural modelling that reveal functional divergence between these paralogs and identify a previously unrecognized spectral tuning site; and at the anatomical level, through species-specific variability in ganglion cell topography and the presence of photoreceptor bundles, that suggest vision has played a significant role in mormyrid evolution.

### Opsin evolution

In mormyrids, the two *lws* genes (*lws1* and *lws2*) most likely originated from the ancestral teleost-specific whole-genome duplication (Cortesi et al., 2026; Liu et al., 2019), since *lws2* is also present in characins (Ostariophysi; Escobar-Camacho et al., 2020) and tarpons (Elopomorpha; Cortesi et al., 2026). The presence of two *lws* genes has previously been reported in *Paramormyrops kingsleyae* and *Gnathonemus petersii* using PCR (Liu et al., 2019), and our study confirms two copies in both the genomes and transcriptomes of all examined mormyrid species. We also report the presence of SWS2 and the absence of SWS1 and RH2 opsins based on both genomic and transcriptomic analyses. In this study we provide the first evidence that both *lws* copies are functional and expressed in the mormyrid retina, with LWS1 representing the dominant opsin and LWS2 expressed at lower levels.

### Tuning amino acid sites for spectral sensitivity and evolution of green sensitivity

The ancient evolutionary divergence of the two *lws* paralogs is also evident in their differentiated protein sequences. The sequence identity between LWS1 and LWS2 of *C. phantasticus* is 77%, differing at 79 amino acid positions. Using a machine-learning model for spectral tuning prediction (OPTICS; Frazer & Oakley, 2026), we identified several sites with an estimated effect greater than a 5 nm λmax shift. Two of the top-ranked sites, 261 and 269 (bovine rhodopsin numbering), are canonical tuning positions known to drive major spectral shifts across vertebrate LWS opsins (Yokoyama; Cortesi et al., 2026). These residues are also part of the well-established “five-sites rule” and “OH-rule” for LWS/MWS tuning in primates and other vertebrates (Yokoyama and Radlwimmer, 1998; Sekharan et al., 2012). In a parallel case of *lws* duplication and functional diversification in mammalian LWS(red)/MWS(green) opsins, most differences have been attributed to five amino acid sites (Yokoyama and Radlwimmer, 1998). Three of these (164, 261, and 269) are also variable in mormyrids, and two (261 and 269) show large effect in both our predictions and structural modelling.

Position 208 showed the highest predicted effect in our analyses and represents a previously unrecognized tuning site. Our structural models corroborate the importance of this site, as one of only sever residues that differ between LSW1 and LSW2 within the retinal binding pocket and one of four sites within this pocket that OPTICS also identified as having strong predicted effects (Supplementary Table S6, S7). Position 208 is located near the β-ionone ring of retinal, alongside 261 and 269, in a region that plays a key role in spectral tuning. At positions 261 and 269, the tuning mechanism is well understood: substitutions between polar and nonpolar residues alter the energy required to excite the visual pigment, thereby shifting the λmax (Sekharan et al., 2012). In contrast, the M208L substitution does not involve a polarity change, indicating that it likely acts through a different mechanism. Our structural models suggest a possible explanation: methionine is bulkier and contains sulfur, and its presence may physically obstruct or reduce the size of the retinal exit channel (Piechnick et al., 2012), thereby influencing chromophore dynamics (Figure 4C). This steric effect could alter the electronic environment of the β-ionone ring, contributing to spectral tuning through a mechanism distinct from the polarity-based shifts at sites 261 and 269.

Although in vitro validation is not yet available for mormyrids, LWS1 and LWS2 have been experimentally characterized in the related knifefish *Chitala ornata* (Liu et al., 2019). Their λmax values (LWS1 = 561.76 ± 2.2 nm; LWS2 = 501.26 ± 1.3 nm) include an unexpectedly large blue shift for LWS2 that could be partly influenced by the M208L substitution. Interestingly, the same M208L mutation is also present in the LWS1–LWS2 opsin pair of tarpons (Elopomorpha; Cortesi et al., 2026). Variation at this residue also recurs in RH1 of two closely related deep-sea fishes, where it is associated with a red-shifted phenotype (Musilová et al., 2019). Within osteoglossiforms, the M208L substitution occurs in *Chitala* (but not in *Gymnarchus*, where both opsins retain 208M) and in all examined mormyrids except *M. caballus*, which carries 208L in both copies. These taxa therefore provide a set of natural comparative models for future functional studies.

To place our findings in a broader evolutionary context, we examined whether amino acid sites responsible for blue-shifted LWS opsins in mammals are also involved in mormyrid spectral tuning. Among vertebrates, blue-shifted LWS opsins have been described in two lineages of rodents and shrews, which have evolved opsins with peak spectral sensitivities of approximately 490 nm (Chi et al., 2020). However, we found only limited evidence for convergence with mormyrids, restricted primarily to site 269, with two additional sites that are likely not important for spectral tuning (Supplementary Table S10). This suggests that the evolution of green-shifted LWS opsins in mormyrids involved a partly distinct set of molecular changes, with site 208 playing a prominent role.

While our spectral predictions are likely not precise in absolute terms—reflecting unavoidable limitations in training-set completeness—machine-learning models such as OPTICS enable high-throughput hypothesis generation at a scale unattainable with conventional mutagenesis studies. This allowed us to screen hundreds of sequence variants and test candidate sites in all possible combinations. Our results highlight site 208 as a strong candidate tuning residue, and we propose that targeted mutagenesis at this position should be prioritized in future functional assays. The involvement of previously unexpected sites is not surprising, and speculation about additional tuning sites has been raised before (Yokoyama, 2008), but systematic identification has only become feasible with machine-learning approaches.

### Spectral sensitivities of the mormyrid eyes, as well as of two LWS opsins

To put the predictions in a biological context, we reviewed what’s been measured in the past based on physiology or in vitro protein measurements. We performed the predictions using *C. phantasticus*, a candidate species that is closely related to and sequence-wise most similar to *Gnathonemus petersii*, a key model in behavioural, physiological, and neuroethological research. Therefore, the conclusions drawn from the LWS opsins of *C. phantasticus* are also applicable to *G. petersii*, as their LWS sequences differ at only two amino acid positions, both located outside regions known to influence spectral tuning.

Our predicted λmax spectral sensitivities fit well within the context of existing physiological measurements. In previous studies, Kreysing et al. (2012) measured absorption spectra of isolated rod and cone outer segments, reporting peak absorptions at 536 nm for rods and 615 nm for cones, and Ciali (1997) measured the physiological sensitivity to 525 nm in *G. petersii*, the model mormyrid species. Our predictions show lower values between 493-511 nm for all Osteoglossiformes rhodopsin (RH1) suggesting that the alternative chromophore, retinal A2, is most likely used to achieve sensitivity in the longer wavelength (Corbo et al., 2021). We confirmed the presence of cyp27c1 transcript, a known converter gene for the A1-to-A2 synthesis (Enright et al., 2015) in most of the sequenced transcriptomes (Supplementary Table S1).

According to Corbo (2021), an A1-based visual pigment (composed of rhodopsin + A1 retinal) with a λmax of ∼500 nm would correspond to an A2 pigment (rhodopsin + A2 retinal) with a λmax of ∼525 nm. Our models predict the rod rhodopsin (RH1) of *G. petersii* to have λmax of 497 and 508 nm in A1-based pigment. The corresponding A2-based pigments would therefore have λmax values between 520 and 534 nm, which agrees well with both the physiological sensitivity to 525 nm monochromatic light reported by Ciali et al. (1997) and the 536 nm absorption measured in rod outer segments by Kreysing et al. (2012).

The situation is less clear for the cone opsins. The predicted λmax of the red-sensitive LWS1 pigment ranges from 545 to 557 nm for the A1 chromophore, i.e., corresponding to 582 to 596 nm for the A2 pigment (opsin + A2 retinal). These values are somewhat below the 615 nm measured in the cone outer segments (Kreysing et al., 2012). To achieve a peak sensitivity of 615 nm in a fully A2-based visual pigment, the equivalent A1-based pigment would need a λmax of approximately 572 nm. This discrepancy between the expected and predicted values suggests that most likely additional amino acid sites and/or other physiological mechanisms contribute to fine-tuning of the visual system in mormyrids, and these factors were not represented in the training data and therefore could not be fully captured by the machine-learning predictions.

We demonstrate the presence of more than one functional visual pigment in the mormyrid retina, supporting the possibility of color vision in this group, as also suggested by some authors (Liu et al, 2019). At the molecular level, our findings indicate that the visual system of mormyrids is more advanced and functionally significant than previously assumed. Color vision has evolved in many vertebrate species living in dim-light conditions, such as frogs (Robertson et al., 2022; Yovanovich et al., 2017), nocturnal geckos (Roth & Kelber, 2004) or deep-sea or nocturnal reef fishes (Musilova et al., 2019, de Busserolles et al., 2021). Our findings highlight that the neural and optical circuits underlying color vision may be more diverse than previously thought, and they emphasize the need for behavioral studies to test color vision in mormyrid fishes.

### Parallel evolution of retina specialization

The mormyrid retina is a highly specialized and complex structure with distinct adaptations that enhance vision in dim-light environments. Among these is a sophisticated grouped retina with photoreceptor bundles (Landsberger et al., 2008; Kreysing et al., 2012) - a feature otherwise found only in certain pelagic, deep-sea, or nocturnal species with enhanced vision, such as tarpons, anchovies, aulopiforms, or pikeperch (Francke et al., 2014; de Busserolles et al., 2020 and references therein). This alone underscores the importance of vision in mormyrids.

Our analyses of ganglion-cell densities across multiple mormyrid species revealed a specialized retina with two main patterns of ganglion-cell distribution: an area centralis, extending into a weak horizontal streak, and an area ventralis. *Hippopotamyrus castor*, presented a third pattern with an area centralis in the dorso-nasal part of the retina. In comparison, the two outgroup species showed yet another pattern with a large area centralis suggesting them being rather visual generalists. Different ganglion cell specializations, i.e. distribution across the retina and their peak cell density, have evolved several times within the mormyrids. 1) The weak horizontal-streak found in some mormyrids likely broadens their horizontal field of high acuity, providing sort of a panoramic view allowing to scan a broad horizon, a configuration associated with open-water habitats (Collin and Shand, 2003; de Busserolles et al., 2014b). By contrast, 2) the ventral specialization likely serves a different function, most plausibly to detect silhouettes from above. A similar ventral high-acuity area is found for example in Amazon river dolphins inhabiting turbid waters (Mass & Supin, 1989), a habitat analogous to that of many mormyrids. An elongated area ventralis is also common in deep-sea fishes that detect prey silhouettes against downwelling light (Warrant and Locket, 2004), such as several species of lanternfishes (de Busserolles et al. 2014) or the pearlside *Maurolicus muelleri* (de Busserolles et al., 2017). In mormyrids, the ventral high-acuity area have evolved independently at least twice (Figure 5). Lastly, the centrally concentrated acuity area, as seen in two non-mormyrid outgroups is typical for visual generalists and is often associated with species inhabiting structured three-dimensional environments or with predatory life history (Collin and Pettigrew, 1988; de Busserolles et al., 2014b). Interestingly, the mormyrid species with horizontal streak exhibit somewhat intermediate pattern of the central acuity with a weaker developing horizontal streak. This may reflect their benthopelagic occurence (Sommer et al., 2024; Tiogué et al., 2022; Kouamélan et al., 2006), although exact habitat preferences of these species remain unknown. Any kind of retina specialization in mormyrids, i.e., ventral acuity or a weak horizontal streak, most likely reflects their needs to use vision in turbid waters. These specializations may be adaptive, similar to the emergence of photoreceptor bundles (with rods and cones) in lower light intesity (Landsberger et al., 2008).

In other teleosts, the position of highest visual acuity also often correlates with feeding ecology, as demonstrated in lanternfishes (de Busserolles et al., 2014), and can vary even among closely related species. Consistent with this pattern, two closely related sister species —*Mormyrus tapirus* and *Mormyrus* sp. “short snout”—show distinct acuity topographies: *M. tapirus* retains a central area with a developing horizontal streak, whereas *M.* sp. “short snout” exhibits a ventral high-acuity area (Figure 5). These differences suggest that visual specialization may contribute to ecological diversification within the group. Mormyrids also show notable trophic variation. Although they primarily consume invertebrates, particularly insect larvae, interspecific differences in stable isotope signatures indicate trophic specialization, even among closely related taxa (Sommer et al., 2024, and references therein). Within *Mormyrus*, significant isotopic divergence among three closely related species supports the idea that vision may play a role in trophic differentiation. Individual variation has likewise been reported: *G. petersii* shows diverse food-searching behaviors involving distinct combinations of sensory inputs (von der Emde & Bleckmann, 1998). By contrast, the osteoglossiform outgroup species *Papyrocranus afer* is omnivorous, feeding across multiple trophic levels without clear habitat or prey preferences (King, 1994). However, comprehensive comparative data on habitat use and trophic ecology remain limited for most mormyrids (Sommer et al., 2024), hence, it is still unclear how consistently retinal specializations align with ecological differences across the family.

Finally, comparing ganglion-cell and photoreceptor-bundle densities in *Mormyrus tapirus* (central–to–horizontal-streak acuity) and *Mormyrops anguilloides* (ventral high-acuity area) revealed that both species share a similar pattern of photoreceptor-bundle density (Figs. 6–7), which is in contrast to the ganglion cell patterns. This indicates that ganglion-cell topography and photoreceptor-bundle distribution have evolved under distinct evolutionary pressures acting on these two retinal traits. In many teleosts, ganglion-cell and photoreceptor topographies align, for example, in pearlsides (*Maurolicus*; de Busserolles et al., 2017) and in several shallow-water species (e.g., centrarchids; Collin & Pettigrew, 1988). However, mismatches have also been documented. In the lanternfish *Myctophum brachygnathum*, a temporal ganglion-cell area co-occurs with a ventral photoreceptor peak (de Busserolles et al., 2014a, 2014b). Likewise, in the cichlid *Metriaclima zebra*, the highest cone densities occur in the nasal and temporal periphery with only a weak horizontal streak, whereas ganglion cells form a pronounced temporal area centralis accompanied by a distinct horizontal streak (Dalton et al., 2017). These comparisons highlight that photoreceptor and ganglion-cell specializations can diverge in both position and inferred function across teleost lineages. Unlike in the aforementioned studies, here we focused on the density of the photoreceptor bundles, and not on the single receptor cells. Since mormyrids live in habitats with low light intensity (turbid waters), the need for larger bundles possibly prevails over other factors acting on photoreceptor spatial distribution in other species.

Mormyrid visual adaptations generally favor temporal resolution and sensitivity over spatial resolution (Landsberger et al., 2008; Pusch et al., 2013). Consistent with this, we found that their spatial resolving power (SRP) is relatively low (1.73 - 4.65 cpd; Table 3). Nevertheless, at least one species (*Mormyrus* sp. “short snout”) attains SRP values comparable to those of some cichlids. For instance, Lake Victoria cichlids exhibit SRP values of 3.3–3.9 cycles per degree, and *Metriaclima zebra* from Lake Malawi reaches ∼4.5 cycles per degree (Dalton et al., 2017). Because cichlids are widely considered visually driven fishes, these comparisons indicate that mormyrid spatial resolution is not as limited as previously assumed. By contrast, in the gymnotiform weakly electric fish *Apteronotus albifrons*, SRP is only 0.54–0.57 cycles per degree, despite the presence of a retinal specialization characterized by elevated ganglion-cell densities in the nasal and temporal retina (Takiyama et al., 2015). Although SRP provides an anatomical estimate of visual acuity, additional factors, such as higher contrast sensitivity in mormyrids due to the amount of expressed rhodopsin as well as their nocturnal activities, will ultimately shape their functional and behavioral visual capabilities.

**Table 3:**
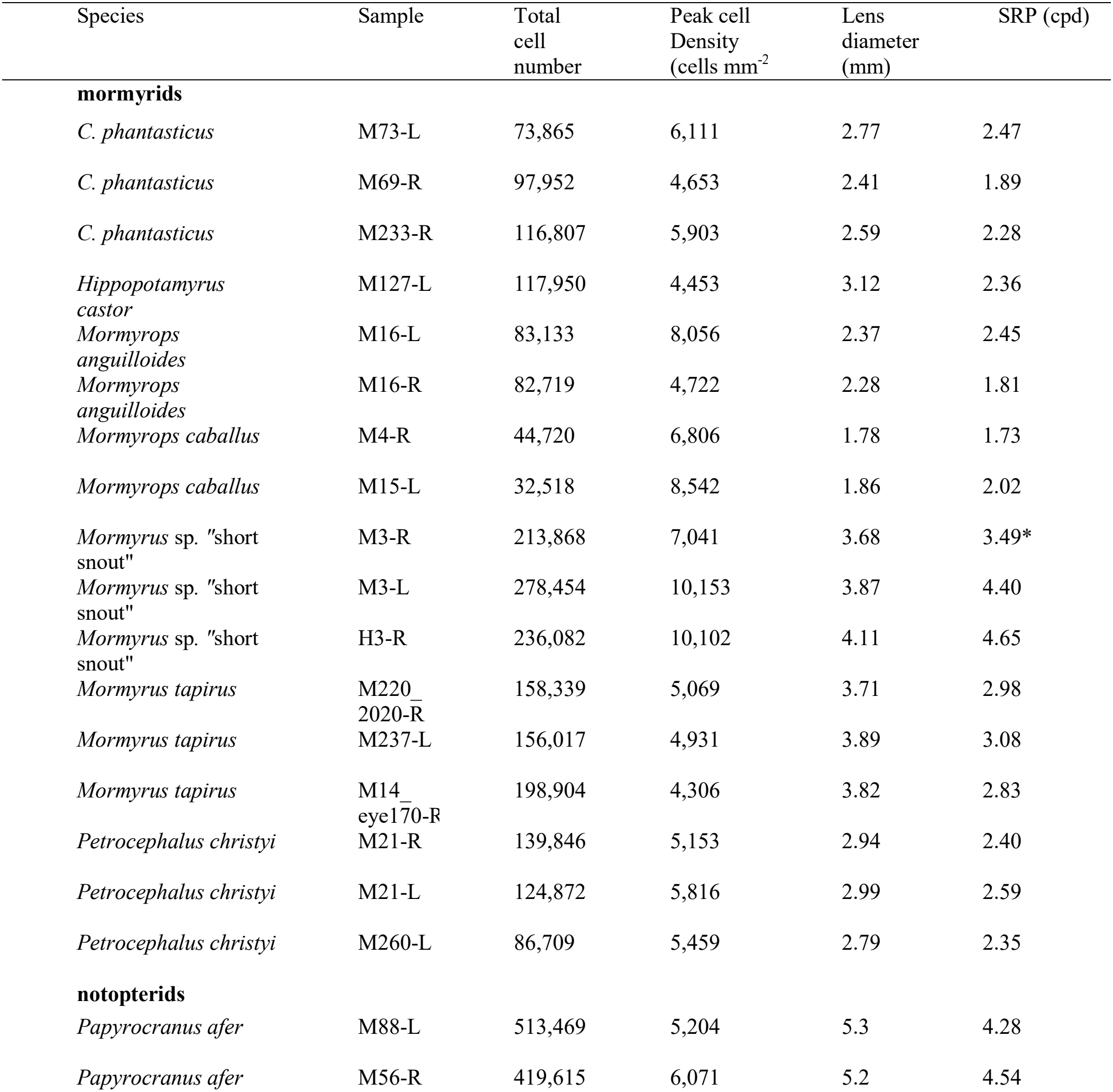
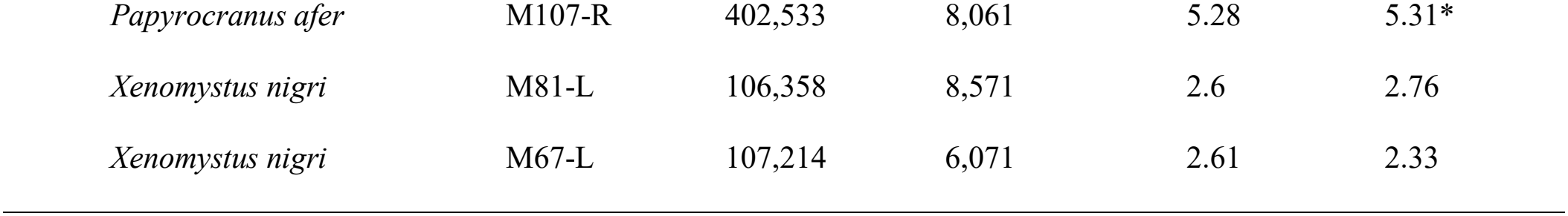
Summary of the ganglion cells quantitative data obtained using the optical fractionator method on wholemounted retinas of seven mormyrid species and two notopterid species. Cpd = cycles per degree. * samples with cuts or shrinkage in the counted region.

| Species | Sample | Total cell number | Peak cell Density (cells mm<sup>-2</sup> | Lens diameter (mm) | SRP (cpd) |
|---|---|---|---|---|---|
| **mormyrids** |  |  |  |  |  |
| *C. phantasticus* | M73-L | 73,865 | 6,111 | 2.77 | 2.47 |
| *C. phantasticus* | M69-R | 97,952 | 4,653 | 2.41 | 1.89 |
| *C. phantasticus* | M233-R | 116,807 | 5,903 | 2.59 | 2.28 |
| *Hippopotamyrus castor* | M127-L | 117,950 | 4,453 | 3.12 | 2.36 |
| *Mormyrops anguilloides* | M16-L | 83,133 | 8,056 | 2.37 | 2.45 |
| *Mormyrops anguilloides* | M16-R | 82,719 | 4,722 | 2.28 | 1.81 |
| *Mormyrops caballus* | M4-R | 44,720 | 6,806 | 1.78 | 1.73 |
| *Mormyrops caballus* | M15-L | 32,518 | 8,542 | 1.86 | 2.02 |
| *Mormyrus* sp. *"*short snout" | M3-R | 213,868 | 7,041 | 3.68 | 3.49* |
| *Mormyrus* sp. *"*short snout" | M3-L | 278,454 | 10,153 | 3.87 | 4.40 |
| *Mormyrus* sp. *"*short snout" | H3-R | 236,082 | 10,102 | 4.11 | 4.65 |
| *Mormyrus tapirus* | M220_2020-R | 158,339 | 5,069 | 3.71 | 2.98 |
| *Mormyrus tapirus* | M237-L | 156,017 | 4,931 | 3.89 | 3.08 |
| *Mormyrus tapirus* | M14_eye170-R | 198,904 | 4,306 | 3.82 | 2.83 |
| *Petrocephalus christyi* | M21-R | 139,846 | 5,153 | 2.94 | 2.40 |
| *Petrocephalus christyi* | M21-L | 124,872 | 5,816 | 2.99 | 2.59 |
| *Petrocephalus christyi* | M260-L | 86,709 | 5,459 | 2.79 | 2.35 |
| **notopterids** |  |  |  |  |  |
| *Papyrocranus afer* | M88-L | 513,469 | 5,204 | 5.3 | 4.28 |
| *Papyrocranus afer* | M56-R | 419,615 | 6,071 | 5.2 | 4.54 |
| *Papyrocranus afer* | M107-R | 402,533 | 8,061 | 5.28 | 5.31* |
| *Xenomystus nigri* | M81-L | 106,358 | 8,571 | 2.6 | 2.76 |
| *Xenomystus nigri* | M67-L | 107,214 | 6,071 | 2.61 | 2.33 |

### Importance of vision in mormyrid fishes

By characterizing the visual system of nine mormyrid species, we reconstructed the evolution of vision-related traits across multiple biological levels, from opsin amino acid sequences and structural models to retinal organization and photoreceptor specializations. Together, these data reveal distinct evolutionary trajectories among species and demonstrate that visual systems in mormyrids have diversified in ways consistent with adaptive evolution.

Previous work highlighted the functional role of vision in mormyrids despite their prominent electrosensory abilities. The grouped retina of *G. petersii*, for example, enhances detection of fast-moving objects in dim light (Pusch et al., 2013; Kreysing et al., 2012), likely by promoting synchronous activation of photoreceptor bundles and maintaining high temporal resolution across variable illumination. Such adaptations suggest that mormyrids may be more crepuscular or diurnal than previously assumed, aligning also with observed daytime activity in species inhabiting shaded microhabitats (Mucha et al., 2022). Although it has been proposed that investment in electrosensation may trade off with visual specialization (Stevens et al., 2013), our results show substantial variation in retinal adaptations even within lineages possessing highly elaborated electrosensory-processing nuclei (Carlson et al., 2011), and hence, with the highly sophisticated electric sense. This indicates that, despite strong selection on the electrosensory system, vision has remained functionally relevant and evolutionarily dynamic across mormyrids.

While our study detects clear retinal specialization and opsin divergence, it is limited by the number of available retinas and future work would possibly integrate contrast sensitivity measurements, color-vision assays, behavioral assays, as well as direct in vitro mutagenesis to confirm the properties of the opsins.

In conclusion, mormyrid vision is more elaborate than previously assumed. Their retinas contain specialized photoreceptor bundles and show parallel evolutionary modifications —ventral or horizontal streaks specialization in ganglion-cell density—that suggest ecological and trophic relevance. Mormyrids retain two ancient *lws* paralogs: red-sensitive LWS1, common in teleosts, and green-sensitive LWS2, rarely preserved in other teleosts. These paralogs have diverged in sequence, with predicted λmax values of ∼550 nm and ∼515 nm respectively, and our analyses identified several candidate tuning sites, including the previously unrecognized position 208. By examining nine species, our comparative approach reveals that visual systems in mormyrids have diversified in ways consistent with adaptive evolution—demonstrating that, even in a lineage renowned for its electric sense, vision has remained functionally significant.

## Materials and Methods

### Sampling

Nine species of the family Mormyridae — *Campylomormyrus phantasticus* (Pellegrin, 1927), *Hippopotamyrus castor* (Pappenheim, 1906), *Marcusenius sanagaensis* (Boden et al., 1997), *Mormyrus tapirus* (Pappenheim, 1905) two undescribed *Mormyrus* species, *Mormyrops anguilloides* (Linnaeus, 1758) *Mormyrops caballus* (Pellegrin, 1927) and *Petrocephalus christyi* (Boulenger, 1920) — were sampled repeatedly over a four-year period (2017–2020) during the dry season (February–March). All fishes were collected from the Sanaga River in Cameroon, including the main channel and selected tributaries (Avo’o and Ndogua), using gill nets and minnow traps. Sampling sites along the main river were located both upstream and downstream of the Nachtigal Falls. Fish collection was conducted under research permits N° 007, 048, 049/MINRESI/B00/C00/C10/C12 and N° 2376/PRBS/MINFOF/SETAT/SG/DAFP/SDVEF/SC/ENJ, issued by the Cameroonian Ministry of Scientific Research and Innovation and the Ministry of Forestry and Wildlife. The two undescribed *Mormyrus* species are referred to here as *Mormyrus* sp. “long snout,” which was sampled only in 2017 and is characterized by an exceptionally elongated snout compared to the other *Mormyrus* species, and *Mormyrus* sp. “short snout,” distinct from the previously described *Mormyrus macrophthalmus* (Günther, 1866). In addition, two notopterid species, *Xenomystus nigri* and *Papyrocranus afer* (Günther, 1868), were obtained through the aquarium trade and used for comparative morphological analyses as osteoglossomorph outgroups. Fish were euthanized using MS-222, after which eyes were immediately dissected. An orientational incision was made on the dorsal side of the cornea and iris, or alternatively, whole heads were fixed for subsequent eye dissection.

### Transcriptomic data

The eyes were fixed in RNAlater and stored at −80°C until further processing. RNA extractions of the isolated retinas were performed using the RNeasy micro kit (Quiagen). The concentration of the RNA was checked on the Qubit Fluorometer and the quality on a 2100 Bioanalyzer (Agilent). The mRNA libraries were created using the NEBNext Ultra II Directional RNA Library Prep Kit for Illumina and NEBNext Poly(A) mRNA Magnetic Isolation Module. The RNA library distribution was assessed on the same 2100 Bioanalyzer (Agilent). Sequencing of the libraries was outsourced to Novogene and sequenced as 150bp paired-end reads. The sequences were checked on FastQC (version 0.11.9; Andrews, 2010) for their quality and then loaded into Trimmomatic version 0.36 (Bolger et al., 2014) for trimming and quality selection (removal of adapter sequences, removal of all reads containing the “N” character and below phred quality score of 20 and trimming of reads with phred quality score of 20 over a window of ten bases). The trimmed reads were read into the Geneious software version 9.1. (Geneious 9.1.0 (https://www.geneious.com)) and at a later stage Geneious Prime (version 2020.2.4; Geneious Prime 2020.2.4 (https://www.geneious.com)). In order to quantify the relative opsin gene expression the transcriptome reads of each species were first mapped against a genomic reference dataset of all visual opsin genes of *Paramormyrops kingsleyae* (being the closest relative available, genome available online (Gallant et al., 2017)) using Medium-Low sensitivity settings in Geneious to receive already a majority of the opsin gene related reads. Based on these mapped reads a more species-specific reference consensus was created and the transcriptome reads were then re-mapped to the respective opsin gene consensus with lowest sensitivity to obtain copy-specific expression levels. The proportion of each opsin gene expression in relation to total opsin gene expression was obtained by using the number of mapped reads and calculating the FPKM (fragments per kilobase of transcript per million reads mapped) which takes the length of the gene and the size of the library into consideration.

### Species tree reconstruction

To provide a phylogenetic framework for the gene expression analyses, we reconstructed a species tree using retinal transcriptomes from all nine mormyrid species. These were complemented with transcriptomic data from *Paramormyrops kingsleyae* (brain; SRR6269972) and *Gnathonemus petersii* (brain; SRR1533698), and rooted using *Gymnarchus niloticus* as an outgroup.

Orthologous genes were identified by mapping one transcriptome per species against the Actinopterygii BUSCO reference dataset, which comprises conserved single-copy genes. Read mapping was performed in Geneious using Medium Sensitivity settings. Only BUSCO loci supported by more than 100 mapped reads were retained for downstream analyses. For each retained locus, a species-specific consensus sequence was exported. Sequences were aligned across species the multiple sequence alignment program MAFFT (Katoh & Standley, 2013), and only genes recovered in at least 11 of the 12 taxa were retained to minimize missing data. All remaining loci were concatenated into a supermatrix.

The final alignment comprised 237 genes totaling 309,620 bp, of which 22,396 sites were variable. Phylogenetic reconstruction was performed in MrBayes v3.1 using two independent Markov chain Monte Carlo runs of 10 million generations each, with the first 25% of samples discarded as burn-in.

### Haplotype networks and opsin gene trees

All opsin gene nucleotide sequences obtained from transcriptomic mapping were used to construct haplotype networks and to perform phylogenetic analyses. Haplotype networks were generated separately for each opsin gene using the minimum spanning network method implemented in PopART v1.7 (Bandelt et al., 1999; Leigh & Bryant, 2015). For *lws2* and particularly *sws2*, transcriptomic recovery was often incomplete; therefore, only a single representative sequence per species (either the consensus sequence or the highest-quality sequence) was retained for network construction. In several cases, sequences were reconstructed from genomic data, specifically *lws2* and *sws2* of *Marcusenius sanagaensis*, and *sws2* of *Mormyrus* sp. “long snout”, *Mormyrus tapirus*, and *Petrocephalus christyi* (see Supplementary Table S1 for details).

For phylogenetic analyses of opsin genes, sequences from the nine focal mormyrid species were combined with sequences from *Gymnarchus niloticus*, representing the sister lineage to all mormyrids. Additionally, published opsin gene sequences from *Paramormyrops kingsleyae* (accession numbers: PGUA0100283, PGUA0100033, PGUA0100050), *Danio rerio* (NM_182891, NM_182892, NM_131253, NM_131254, NM_131586, NM_001110280, NM_131319, NM_001002443, NM_001313715, NM_131192, NC_0133186, NC_0133183), *Oryzias latipes* (NC_019863, NC_019865, NC_019881), *Oreochromis niloticus* (NC_031970, NC_031981, AY775108, AF247116, AF247128), *Megalops cyprinoides* (CM023709, CM023712), *Cyphocharax magdalenae* (MT310731, MT310746), and *Chitala ornata* (MG584730) were included. All sequences were aligned using MAFFT as implemented in Geneious Prime and analyzed in MrBayes v3.2.6 (Ronquist et al., 2012) using Markov chain Monte Carlo (MCMC) sampling for 1 million generations. The ancient vertebrate opsin VAα from *Danio rerio* was used as the outgroup. Chains were sampled every 100 generations, with the first 25% discarded as burn-in. Phylogenetic inference employed the GTR substitution model with gamma-distributed rate variation across sites and a proportion of invariant sites. For *Gnathonemus petersii*, we mined the four opsin genes from an unassembled genome (accession number: SRR4409632).

### Prediction of spectral properties of opsin proteins

We predicted the peak spectral sensitivity (λmax) of visual opsins, including *SWS2*, *RH1*, *LWS1*, and *LWS2*, for all nine mormyrid species examined in this study, as well as *Paramormyrops kingsleyae* (whole-genome sequence available). Two additional outgroup species were included: *Gymnarchus niloticus* (Gymnarchidae; this study) and *Chitala ornata* (Notopteridae; Liu et al., 2019).

Predictions were generated using OPTICS (Frazer & Oakley, 2026), a machine-learning tool that estimates opsin λmax values from unaligned amino acid sequences. OPTICS models are trained on the Visual Physiology Opsin Database (VPOD; Frazer et al., 2024). We used the whole-dataset model augmented with Mine-n-Match (MNM) data, which incorporates *in vivo* spectral measurements in addition to heterologous expression data, thereby expanding genotype–phenotype coverage. Sequences were encoded using amino-acid physicochemical properties (AA_prop), which represents each residue by twelve physicochemical descriptors rather than binary presence/absence; this encoding improves predictive accuracy and facilitates mechanistic interpretation (Frazer & Oakley, 2026). In addition, we explored all combinations of four alternative training datasets (whole-dataset, wildtype, vertebrate, vertebrate–wildtype), with or without MNM augmentation, and with either AA_prop or one-hot encoding. This resulted in 16 prediction runs for each of the 12 species and four opsin genes (Supplementary Table S4).

To investigate the effects of individual amino acid substitutions in more detail, we focused on *Campylomormyrus phantasticus*. We identified 79 amino acid differences between LWS1 and LWS2 in this species and generated in silico mutants in which each site was substituted individually with the paralogous residue. λmax was predicted for all resulting sequences, yielding 158 predictions (79 substitutions in LWS1 and 79 in LWS2; Table 2; Supplementary Tables S4 and S5).

OPTICS was also used to predict λmax values for an additional set of 512 in silico–generated opsin sequences derived from wild-type *C. phantasticus*. These sequences comprised all possible combinations of amino acid substitutions at eight selected sites (118, 160, 164, 217, 208, 231, 261, 269) in both LWS1 and LWS2 backgrounds (Figure 3).

### Structural modelling of mormyrid LWS opsins

Three-dimensional structures of LWS1 and LWS2 from *Campylomormyrus phantasticus* were predicted using Boltz-2 (Passaro et al., 2025), a deep learning-based protein structure prediction method. The chromophore 11-cis-retinal, covalently bound to the conserved lysine (Lys296 in bovine rhodopsin numbering), was positioned manually using PyMOL (Schrödinger, LLC) based on the retinal geometry in bovine rhodopsin (PDB: 1GZM).

The retinal binding pocket was defined as all residues with at least one atom within 6 Å of the retinal–lysine complex. Residues were categorized into three distance shells: close (<4 Å), medium (4–5 Å), and far (5–6 Å). To enable cross-species comparison and consistent position numbering, LWS1 and LWS2 sequences were aligned to bovine rhodopsin using MAFFT; all residue positions in the text and figures are reported in bovine rhodopsin numbering. Conservation between LWS1 and LWS2 was assessed by mapping aligned positions and identifying substitutions within the binding pocket. Analysis and visualization were performed using PyMOL with custom Python scripts.

### Retinal organization, topography, and spatial resolving power

Either enucleated eyes or whole heads were fixed in 4% paraformaldehyde in PBS for 24 h and subsequently transferred to PBS containing sodium azide (0.1 g NaN□ per 100 ml PBS) for storage. Eyes were enucleated and an incision in the dorsal cornea and iris was performed to preserve orientation. For retinas used in histological preparations, fixation was performed in 2.5% glutaraldehyde in PBS.

Retinal wholemounts were prepared following standard protocols (Stone 1981, Coimbra et al. 2006, Ullmann et al. 2011), to accommodate the exceptional fragility of the mormyrid retina. The cornea was removed to expose the and remove the lens which was then measured with digital callipers to 0.01 mm. The sclera and choroid were carefully, and four radial cuts were then made to flatten the retina. the majority of the tapetum lucidum wasgently removed using fine forceps and paintbrushes. The optic nerve was severed as the final step. Retinas were bleached overnight in 3% hydrogen peroxide in PBS and rinsed three times in PBS for five minutes each.

For ganglion cell analysis, retinas were whole-mounted ganglion-cell layer facing up on gelatinized glass slides, left to dry overnight in formalin vapor, stained with 0.1% cresyl violet following the Nissl staining protocol of Coimbra et al. (2006) and cover slipped with Entellan New (Proscitech). Possible shrinkage during staining was considered negligible and, if present, confined to the retinal margins, as the retinal whole-mount was attached to the slide during the entire staining process (Coimbra et al., 2006). For photoreceptor analysis, retinas were whole-mounted photoreceptor layer facing up on glass slides in 100% glycerol.

Topographic analyses were conducted using Stereo Investigator software (version 11; MicroBrightField Inc., Williston, USA) and the optical fractionator method (West et al., 1991), modified for retinal wholemounts following Coimbra et al. (2009, 2012). The full protocol is described in de Busserolles et al. (2014a, 2014b). Each retina was treated as a single section, with the total thickness (cut and mounted) set to 10 µm. Slides were examined under Olympus BX51 microscope equipped with a motorized stage and a digital camera. Retinal outlines were traced using a 10× objective (numerical aperture 0.4), while cell count was performed randomly and systematically with a 60× oil immersion (numerical aperture 1.35) . The Schaffer coefficient of error (CE), reflecting the accuracy of density estimates (Glaser & Wilson, 1998; Slomianka & West, 2005), was maintained below 0.1 by using approximately 200 counting sites per retina. Counting frame sizes were optimized for each species and kept constant within species, while grid sizes varied according to retinal and body size (Supplementary Table S11, S12). To obtain a more accurate estimate of the ganglion cell peak density, sub-sampling was performed in the highest cell density area using the same counting frame but with half the grid size (Table S13).

Because of the fragility of mormyrid retinas, sample sizes were sometime limited and, in some cases, both eyes from a single individual were used (*Mormyrus* sp. “short snout (M3_L and R), *Mormyrops anguilloides* (M16_L and R) and *Petrocephalus christyi* (M21_L and R); also marked by the * symbol in Figure 5).

Direct photoreceptor counts from retinal wholemounts were not feasible due to the distinctive “grouped retina” of mormyrids, in which photoreceptors are arranged in guanine-lined reflective cups forming functional bundles (Kreysing et al., 2014). During dissection, removal of the tightly connected choroid and choroidal tapetum lucidum resulted in partial loss of photoreceptor layer, leaving only the bundle structures (hexamers in radial section). As cone cell borders were indistinct and unsuitable for accurate counting (see Figure 6), we counted the bundles only, treating each bundle as a functional unit.

Scanning electron microscopy (SEM) was used to visualize photoreceptor-bundle arrangement in Mormyrus tapirus, Hippopotamyrus castor, and Campylomormyrus phantasticus (one individual per species). Samples were prepared following Nebesářová and Hyliš (2022). Previously paraformaldehyde–glutaraldehyde-fixed eyes were cut with a scalpel to expose retinal cross-sectional surfaces. Tissue pieces were subsequently fixed in 2.5% glutaraldehyde in 0.1 M cacodylate buffer (pH 7.2) for 24 h and postfixed in 2% osmium tetroxide in the same buffer. Samples were dehydrated through a graded ethanol series followed by acetone, critical-point dried using CO□(Bal-Tec CPD 030), mounted on SEM stubs, and sputter-coated with a 2-nm gold layer (Bal-Tec SCD 050). Specimens were examined using JEOL JSM-IT200 and TESCAN MIRA3 scanning electron microscopes. Images were used for qualitative assessment of photoreceptor-bundle organization.

Topographic maps were constructed in RStudio (version 1.4.1717; RStudio Team, 2021) using XML files exported from Stereo Investigator according to Garza-Gisholt et al. (2014). The Gaussian kernel smoother from the Spatstat package was used (Baddeley and Turner, 2005) and the sigma value was adjusted to the grid size. Heat maps were generated in R and subsequently refined for visualization in Inkscape (version 1.0.2-2).

Spatial resolving power (SRP) was calculated from the peak ganglion cell density (PGC, cells mm□²) as described by Collin and Pettigrew (1989). Briefly, the angle subtending 1 mm on the retina (angle α) can be calculated as follows:

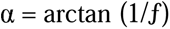

where f, the focal length or distance from the centre of the lens to the retina, is 2.55 times the radius of the lens in teleost fishes (Matthiessen’s ratio; Matthiessen, 1882). Knowing α, the PDG and the fact that two ganglion cells are needed to distinguish a visual element from its neighbour, the acuity in cpd can be calculated as follows:: SRP = (PGC / α) / 2.

## Acknowledgments

We deeply thank the QBI institute in Brisbane which allowed GMS to learn the retinal wholemount methodology under the supervision of FdB and the QBI Advanced Microscopy Facility using Stereo Investigator, which was supported by an ARC LIEF grant (LE100100074). We express sincere gratitude to Assoc. Prof. Hana Kubová for providing access and support of the stereology StereoInvestigator system at the Institute of Physiology of the Czech Academy of Sciences. We gratefully acknowledge Monika Kłodawska and Samuel Didier Njom for their valuable help in the sample collection. We are very thankful to the local fisherman Raphael Abanda for his indispensable assistance and our field guides Jean-Claude Remix and Gregoire Kayoum from the “Institut de Recherche pour le Développement (IRD),” as well as our hosts in the Batchenga village. We further deeply thank the local people of the Batchenga community for allowing us to fish in their territory.

## Author contributions

Conceptualization: GMS, AI, FdB, ZM Methodology: GMS, FdB, PK, ZM Sample collections: GMS, AI, ARBN, ZM

Investigation: GMS, AI, PK, XD, FSH, SAF, THO, FdB, ZM

Visualization: GMS, XD, PK, ZM Supervision: FdB, ZM Writing—original draft: GMS, ZM Writing—review & editing: all authors

## Data and materials availability

All data are available in the main text or the supplementary materials. Genetic data are available on GenBank database, accession numbers listed in Table S1.

## Supplementary Materials

Supplementary Tables S1-S13.

